# Stage-specific expression of a *HAP2/GCS1* ortholog in the parasitic ciliate of freshwater fish, *Ichthyophthirius multifiliis*

**DOI:** 10.64898/2026.12.18.774676

**Authors:** Shuvo Saha, Mozammal Hossain, Marie Umbarger, Sharanya S. Bettadapura, Rocky An, Daniel Kolbin, Wei-Jen Chang, Donna Cassidy-Hanley, Theodore G. Clark, Jennifer F. Pinello

**Author notes:** **Corresponding author:** Jennifer F. Pinello.

## Abstract

HAP2/GCS1 is broadly conserved membrane fusion protein responsible for zygote formation in a wide range of eukaryotic taxa. Its expression is restricted to mating reactive cells making it an ideal marker for sexual activity in organisms that have yet to be characterized as sexual, including *Ichthyophthirius multifiliis*, a commercially important parasitic ciliate that infects freshwater fish. Although SNP analysis of DNA from geographic isolates strongly suggests that *I. multifiliis* is sexually active, a sexual stage has yet to be identified in this species. Here we describe a single *HAP2/GCS1* ortholog in *I. multifiliis* encoding a ∼91 kDa protein with all the hallmarks of a class II membrane fusion protein. Analysis of stage-specific transcripts found that expression of *I. multifiliis* HAP2/GCS1 mRNA occurs primarily in theronts, the infective stage of the parasite which develops outside the host. Finally, while this newly described gene predicts an obvious gamete fusogen ortholog, we found that the ectodomain of the parasite protein was unable to substitute for the same region of HAP2/GCS1 from *Tetrahymena thermophila,* arguing that interactions between the fusogen and other species-specific molecular factors may be required for successful fertilization.

**Key Findings:**

- A single HAP2/GCS1 ortholog was identified in *Ichthyophthirius multifiliis*.
- Structural modeling revealed a conserved class II membrane fusogen architecture.
- HAP2/GCS1 showed stage-specific expression in *Ichthyophthirius multifiliis*.
- Functional assays suggest species-specific requirements for HAP2/GCS1-mediated fusion.

## Introduction

Sexual reproduction is widespread among eukaryotes and is a fundamental biological process that enables genetic diversity and species survival (Kondrashov, 1993). While many organisms exhibit a clearly defined sexual cycle, others lack evidence of gamete formation or overt sexual activity involving syngamy (Chaparro-Pedraza *et al*., 2024). Despite this, many unicellular eukaryotes are assumed to be cryptically sexual based on the presence of conserved meiotic genes, suggesting that sexual reproduction may occur even in the absence of directly observable events (Dunthorn and Katz, 2010; Speijer *et al*., 2015; da Silva and Machado, 2022). The parasitic ciliate, *Ichthyophthirius multifiliis* (henceforth called *Ich*), is one such organism.

The etiologic agent of “white spot” in freshwater fish, *Ich* causes a highly contagious, often lethal disease that has a significant impact on commercial aquaculture and aquarium hobbyists worldwide (Martins *et al*., 2000; Dickerson, 2006). Currently, no vaccines or large-scale effective treatments are available to treat this disease (Dickerson, 2012). *Ich* exhibits a relatively simple, morphologically-characterized life cycle (Fig. 1) with no intermediate hosts and two principal life stages comprised of host-associated trophonts and the free-swimming theronts (Matthews, 2005; Dickerson, 2012) (Fig. 1). Upon host contact, theronts penetrate the surface mucosa and differentiate into trophonts, which feed on the epithelium of the skin and gills resulting in tissue damage. After an extended period of growth, mature trophonts exit the fish and develop into tomonts, which sink to the substrate of the aquatic environment where they undergo a series of rapid cell divisions to form tomites. The tomites then hatch to form new infectious theronts, thereby completing the life cycle.

**Figure 1.**
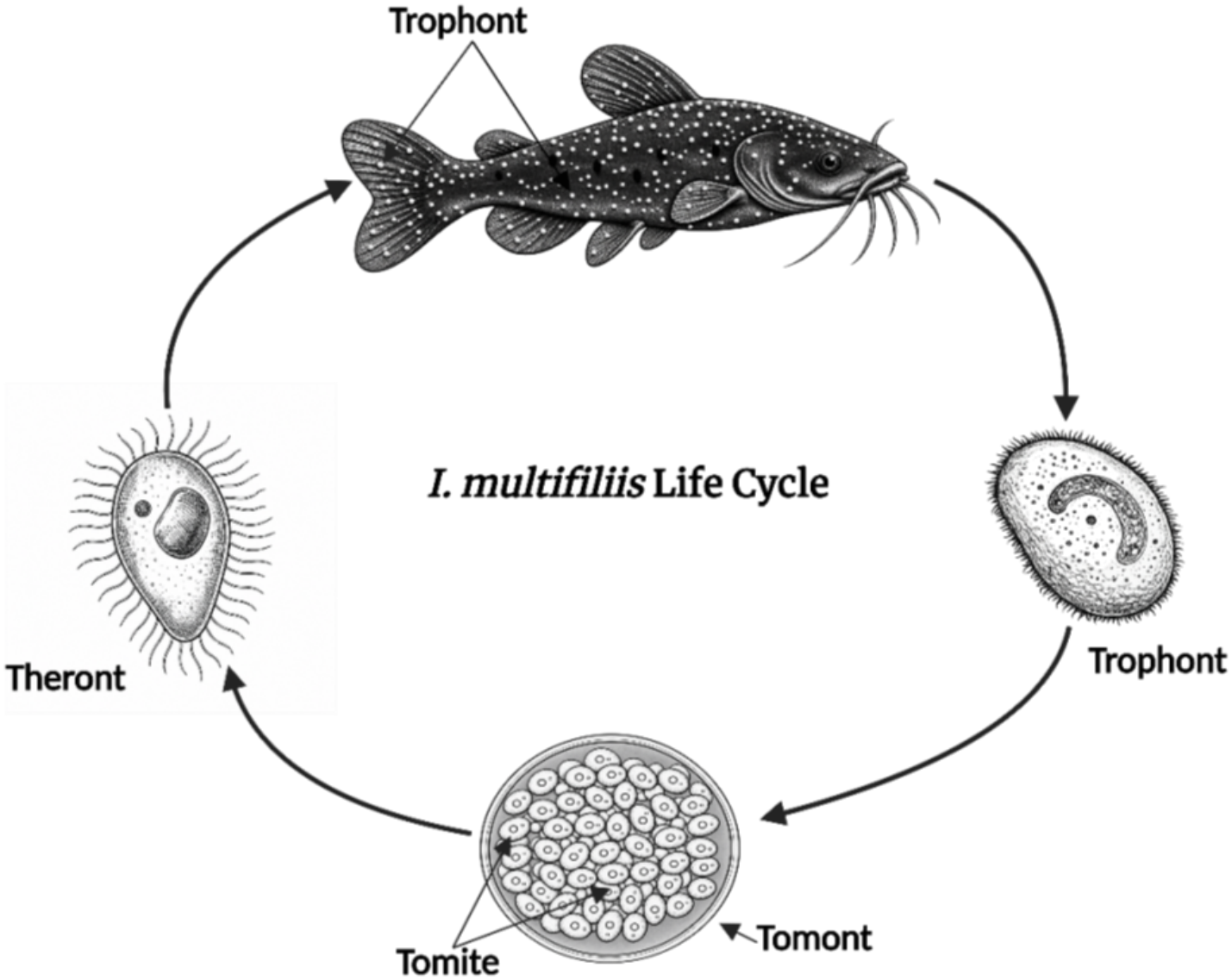
Life cycle of *Ichthyophthirius multifiliis*. Illustrative depiction of the major developmental stages of *I. multifiliis*. Free-swimming theronts infect the host and develop into trophonts within the surface epithelium. Mature trophonts leave the host and develop into tomonts, which undergo divisions to produce tomites. After release from the tomont wall, each tomite differentiates into an infective theront, completing the life cycle. License: Created in BioRender. Saha, S. (2027) https://BioRender.com/4rr05f3

Although a sexual phase has yet to be described in *Ich*, several lines of evidence suggest that this parasite may be cryptically sexual. Meiotic genes have been identified within the *Ich* macronuclear genome including at least seven orthologs associated with either meiotic genome rearrangement or the formation of a so-called “conjugation junction” (see below) in sexually active ciliates (Chi *et al*., 2014; MacColl *et al*., 2015). A past assembled EST library also found that transcripts encoding proteins associated with GO terms “reproduction” and “developmental process” were four times more prevalent in theronts than in trophonts (Cassidy-Hanley *et al*., 2011). More definitively, analyses of single nucleotide polymorphisms (SNPs) at 14 independent somatic gene loci argue that *Ich* exchanges genetic information in the wild (MacColl *et al*., 2015). Lastly, *Ich* is notoriously difficult to maintain in the laboratory, due in large part to spontaneous loss of infectivity after multiple rounds of infection (Hurley, 1999). The inability to maintain cultures has often been ascribed to senescence, which in other ciliates, can occur in the absence of sexual reproduction (Bell, 1988).

Ciliates divide their germline and vegetative functions among two morphologically distinct nuclei, a large polyploid macronucleus which is transcriptionally active, and one or more diploid micronuclei which are transcriptionally silent during vegetative growth. During sexual reproduction, micronuclei divide meiotically to generate haploid pronuclei that are exchanged between mating cells. Although ciliate species lacking micronuclei are known to exist (Doerder, 2014), micronuclei are present at all stages of the *Ich* life cycle, satisfying at least one necessary requirement for sexual reproduction in this taxon (Coyne *et al*., 2011).

Nutrient deprivation is a major driver of mating competence in sexually active ciliates. Starved cells stop dividing and form mating types (equivalent to gametes) that recognize each other and adhere to form mating pairs. In relatives of *Ich* including the well-studied hymenostomatids, *Paramecium* and *Tetrahymena*, pairing occurs at a region of specialized membrane at the anterior ends of cells known as the conjugation junction where membrane pore formation allows pronuclear exchange and subsequent karyogamy (Cole and Sugai, 2012; Cervantes *et al*., 2013; Pinello *et al*., 2024). Nevertheless, pairing is rarely if ever seen in laboratory cultures of *Ich* theronts, the stage most closely resembling free-swimming *Paramecia* and *Tetrahymena*.

Still, microscopic images purporting to show fusion between newly invading theronts and trophonts already established on fish have been reported (Matthews *et al*., 1996). Although speculative, such images have been suggested to represent a form of anisogamous mating (akin to the fusion between macro- and micro-gamonts in Karyorelectid ciliates) rather than the type of conjugation that occurs between the isogamous mating types of other ciliates like *Paramecium* and *Tetrahymena* (Matthews *et al*., 1996).

Recent studies have identified the single-pass transmembrane protein, HAP2/GCS1, as an ancestral gamete fusion protein required for fertilization across a broad range of eukaryotic taxa (Mori *et al*., 2006; Liu *et al*., 2008; Hirai *et al*., 2008; Cole *et al*., 2014; Camacho-Nuez *et al*., 2017; Ramakrishnan *et al*., 2019; Catta-Preta *et al*., 2023; Blaha *et al*., 2025). In *Tetrahymena thermophila*, HAP2/GCS1 is expressed during mating and is responsible for the formation of membrane fusion pores between conjugating cells, enabling the exchange of meiotic pronuclei (Orias *et al*., 1983; Cole *et al*., 2014, 2015; Pinello *et al*., 2017). Because HAP2/GCS1 is essential for fertilization in *Tetrahymena* and many other species and has no other known functions outside of sexual reproduction in eukaryotes more generally, we sought to mine the *Ich* genome for the presence of a *HAP2/GCS1* ortholog and assess its relative expression at different stages of the life cycle as a potential readout for sexual activity.

Here, we identify a gene encoding a 788 amino acid protein with strong homology to *T. thermophila* HAP2/GCS1. Structural modeling analysis indicates that the *Ich* gene product adopts the same architecture as HAP2/GCS1 proteins from other species, and transcriptional profiling reveals that the parasite gene is expressed predominantly by theronts. Together, these findings provide evidence of a conserved gamete fusion machinery in *Ich* and identify theronts as the putative sexual stage of the parasite life cycle.

## Materials and methods

### Growth and Collection of Parasites

*Ich* (strain G15) was maintained on 10-25 g juvenile channel catfish by serial exposure of naive fish to infected animals at a fixed ratio of 5:1 in 15 gal aquaria (Li *et al*., 2023). At 6-7 days post-infection (21°C), mature trophonts were released from the epidermis of infected fish by gentle rubbing in jars containing 0.5-1 L carbon-filtered H_2_O. Trophonts were then selectively collected by seiving on stacked wire mesh screens (USA Standard Sieve, ThermoFisher). Large debris was retained on the first screen (250 μm pore size), while trophonts were retained on the second (38 μm pore size) allowing small particulates including bacteria to pass through. Trophonts were immediately washed off the screen using a gentle stream of carbon-filtered H_2_O and collected by low speed centrifugation (300 × g for 2 m) in 100 mL oil centrifuge tubes. The loose cell pellet was resuspended in 100-500 mL carbon filtered H_2_O and trophonts allowed to continue development (to tomonts, then tomites) in shallow glass dishes, or immediately re-centrifuged and used for RNA isolation (see below).

For collection of theronts, mature trophonts were differentiated for 18-24 hrs at 21°C in shallow glass dishes to allow parasites complete development. An intermediate-stage tomite sample was collected when a majority of parasites had reached the 8-64 cell stage (roughly 3-6 hrs post-encystment). To collect theronts, cells were first decanted over a wire mesh sieve (38 μm pore size) which retained undivided/dead trophonts and allowed theronts to pass through. Theronts were then collected by centrifugation at 300 × g for 2 m and the resulting cell pellets used immediately for RNA isolation (see below). For tomites, cysts adhering to the walls of the container were dislodged with a rubber policeman and harvested by low speed centrifugation as above.

### Tetrahymena cultures

*T. thermophila* strains were obtained from the *Tetrahymena* Stock Center (https://sites.wustl.edu/tetrahymena/) and grown at 30°C in NEFF medium (0.25% proteose peptone, 0.25% yeast extract, 0.5% glucose, 33.3 µM FeCl_3_) and starved in 10 mM Tris buffer (pH 7.5) (Pinello, 2017). For mating, cells were maintained in Tris buffer for up to 48 hrs, then mixed in equal numbers to a final concentration of 2 × 10^5^ cells/mL.

### RNA isolation and cDNA generation

At various stages of the life cycle, *Ich* were collected by low-speed centrifugation as described above, and cell pellets homogenized in TRIzol™ reagent (Thermo Fisher Scientific). Total RNA was extracted according to the manufacturer’s instructions and quantified using a NanoDrop One spectrophotometer (Thermo Fisher Scientific). To eliminate residual genomic DNA (gDNA), RNA samples were subjected to DNase treatment followed by TRIzol™ phase separation and column-based purification. Briefly, 5 µg of total RNA was treated with ezDNase™ (SuperScript™ IV First-Strand Synthesis System, Thermo Fisher Scientific) according to the manufacturer’s protocol. Then 1^rst^-strand cDNA was synthesized from DNase-treated RNA using the SuperScript™ IV 1^rst^-Strand Synthesis System (Thermo Fisher Scientific) using an oligodT primer and according to the manufacturer’s protocol. Parallel no reverse transcriptase (noRT) controls were included for all samples. Successful removal of genomic DNA was verified by endpoint PCR using Phusion DNA polymerase (New England Biolabs) with primers (Supplementary Table 1) targeting the HAP2 transcript. No amplification was detected in noRT controls following DNase treatment, and expected amplicons were detected in corresponding cDNA samples, confirming effective genomic DNA removal.

### 5’ Rapid Amplification of cDNA Ends (5’-RACE)

*Ich* HAP2 theront RNA was reverse transcribed using a PNK (New England BioLabs) phosphorylated gene-specific IchHAP2GSP1rev primer (Table. S1) and treated with RNAseH (Thermo Fisher). Reaction products were then purified on a Qiagen PCR clean-up column and eluted with 60°C sterile, ddH_2_O. 12 μL of the resultant purified cDNA was then circularized in an intramolecular ligation mediated by T4 RNA ligase (New England BioLabs) according to the approach developed by (Eyal *et al*., 1999). The ligation reaction (30 μl) was allowed to proceed overnight at room temperature and contained 3 μl of 10 mM ATP, 5 μl of 50% PEG 8000, 4 μl ddH_2_O, as well as 3 μl of both the ligase and the 10× buffer provided (New England BioLabs). A nested inverse PCR (with the primer sets IchHap2for2 / IchHap2GSP3.75rev, followed by IchHap2for3 / IchHap2GSP4rev, Tm = 61°C, and extension times of 30 and 45 seconds respectively) of single-strand circles using Phusion polymerase (ThermoFisher) with manual hot start. These blunt-ended PCR products were then cut from the gel, cloned into a pCR™4Blunt-TOPO® plasmid vector (ThermoFisher) and transformed into *E. coli* competent cells (Lucigen). The purified plasmid DNA was first restricted with EcoRI to identify the transformant clones that contained the 5’ RACE PCR product, then Sanger sequenced at the Cornell Biotechnology Resource Center using an M13rev primer.

### Definition of the Ich HAP2/GCS1 transcript

Introns of the *Ich HAP2/GCS1* ortholog were confirmed by aligning a published transcriptome dataset (BioProject: PRJNA923179, SRA: SRS16433465) to the reference *Ich* (strain G5) macronuclear genome sequence (BioProject: PRJNA49999, RefSeq Assembly GCF_000220395.1) (Coyne *et al*., 2011). The SRS16433465 dataset contains 37,232,000 pairs of paired-end Illumina reads derived from the transcripts of trophont cells isolated from three-spined stickleback and was published in 2023 by the Centre for Environment, Fisheries and Aquaculture Science (Cefas) in the United Kingdom. These reads were aligned to the *Ich* macronuclear genome using TopHat2 (v2.1.1) (Kim *et al*., 2013) with default parameters. A total of 52.9%, (or 19,702,664 pairs of reads) were mapped to the genome. The mapping results were graphically displayed along with the original gene models using Integrative Genomics Viewer (IGV v2.3.91) (Thorvaldsdóttir *et al*., 2013). The *HAP2/GCS1* gene is located on the scaff_1120509249708 (GenBank: NW_004087422). Analyses of the cDNA sequence obtained from 5’RACE sequencing results as well as mapped reads from an additional *Ich* transcriptional study (BioProject: PRJNA991275, SRA: SRX20906964 - SRX20906956) (Yang *et al*., 2023) further confirmed the newly annotated *Ich HAP2/GCS1* cDNA sequence given in Supplementary data 3. Primary sequence alignments generated for Fig. 2B were done using <u>Clustal Omega</u> (Sievers *et al*., 2014) and visualized using <u>ESPript 3.0</u> (Gouet *et al*., 1999).

**Figure 2.**
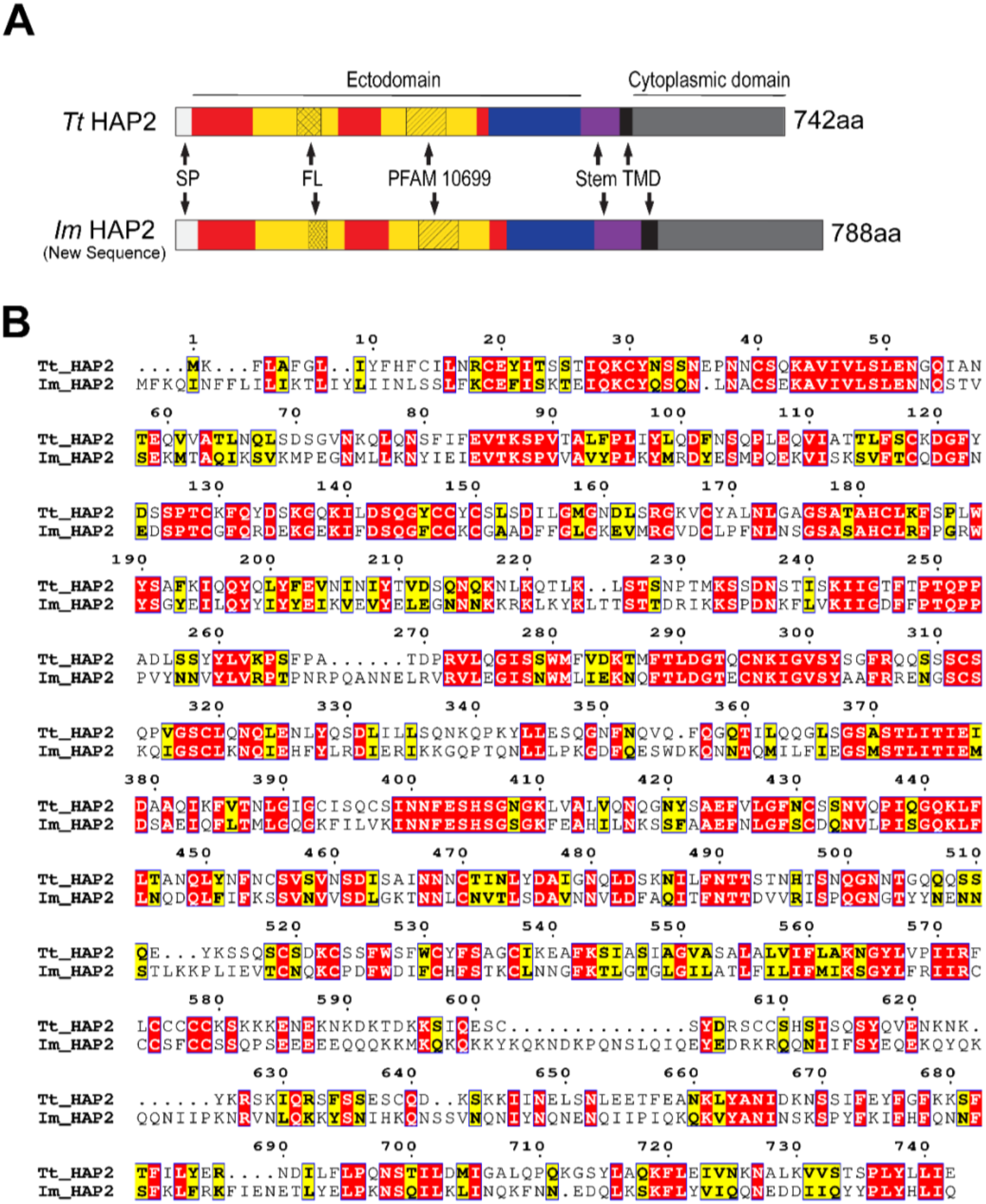
Comparative analysis of *Ichthyophthirius multifiliis* HAP2 (*Im*HAP2) and *Tetrahymena thermophila* HAP2 (*Tt*HAP2). **(A)** Schematic comparison of the organization of conserved domains between TtHAP2 and the updated ImHAP2 amino acid (aa) sequence identified in this study. SP, signal peptide, white; FL, fusion loop, crosshatched yellow; PFAM10699, HAP2/GCS1 domain, diagonal lined yellow box; TMD, transmembrane domain, black; cytoplasmic domain, gray; and class II fusogen structural domains: domain I (red), domain II (yellow), and domain III (blue). The previous computationally mis-annotated *Im*HAP2 sequence lacked portions of the N- and C-termini. **(B)** Pairwise primary sequence alignment of *Tt*HAP2 and *Im*HAP2. Residues are colored and framed according to conservation level, with identical residues shown as white characters on a red background and conserved substitutions highlighted in yellow.

### Quantitative PCR

HAP2 RNA expression in *Ich* samples was measured by SYBR Green–based quantitative real-time PCR (qPCR) using a QuantStudio™ 5 Real-Time PCR System (384-well format; Thermo Fisher Scientific, REF #A28135). Reactions (10 µL total volume) contained PowerTrack™ SYBR™ Green Master Mix (5 µL; Thermo Fisher Scientific, Cat. A46012), Yellow Sample Buffer (0.25 µL), forward (H2F) and reverse (H2R) primers (Supplementary Table S1) at a final concentration of 250 nM each, 1 µL of cDNA template, and nuclease-free water to volume. Cycling: 50°C 2 m; 95°C 10 m; 40 cycles of 95°C 15 s and 60°C 60 s; then dissociation analysis (95°C 15 s, 60°C 1 m, 95°C 15 s with a 0.075 °C/s ramp across the melt segment). Passive reference dye was ROX™ and reporter was SYBR™ Green. Each biological sample and target was run in technical triplicate (Supplementary Figure 1). Ct values from technical replicates were averaged to obtain a single value per biological replicate. Expression levels were normalized to β-tubulin using the ΔCt method (ΔCt = Ct*_HAP2_* − Ct*_β-tubulin_*). Relative expression was calculated using the ΔΔCt method with the tomont stage as the baseline (fold change = 1), where ΔΔCt = ΔCt*_sample_* − mean ΔCt*_tomont_*, and fold change was calculated as 2*^-ΔΔCt^*. No RT and no-template negative controls were included and showed no amplification both in qPCR and as visualized on a 2% agarose gel. Per-sample fold-change values (biological replicates) were analyzed in GraphPad Prism (v10.6.1.892). Data normality were evaluated by confirming normal distribution (Shapiro–Wilk p > 0.05) and unequal variances (F-test p = 0.0002). Evaluation of statistical significance between sample groups was evaluated using an unpaired, two-tailed Welch’s t-test (t = 3.81, df = 4.04, p = 0.0186).

### Structural modeling

Structural models of HAP2 ectodomains were predicted using AlphaFold3(Abramson *et al*., 2024) (https://alphafoldserver.com, accessed in October 2025). For *Ich*, the HAP2/GCS1 ectodomain (residues 29–510) was predicted with the corrected amino acid sequence described in this study (Supplementary data 4). For *Tetrahymena*, the HAP2/GCS1 sequence, GenBank: AIA57699.1 (Cole *et al*., 2014), residues 20–500) were used to predict the ectodomain protein structure. The post-fusion ectodomain crystal structure of *Chlamydomonas reinhardtii* HAP2; PDB ID: 6DBS (Feng *et al*., 2018) was used for comparison. For each protein structure prediction, five models were generated using default server parameters. Homotrimeric assemblies were predicted by submitting three identical chains (A/B/C). Trimeric forms of the post-fusion HAP2 ectodomains were ranked by pLDDT, pTM and ipTM. Per-residue predicted aligned error (PAE) plots were rendered with the PAE Viewer webserver (Elfmann and Stülke, 2023) (https://pae-viewer.uni-goettingen.de/) using .json and .pdb files extracted from AlphaFold server. All coordinate handling, visual analyses, and figure preparation were done using PyMOL software (v3.1.6.1)(Schrödinger, LLC, 2015) and Adobe Illustrator 2025 (v29.5.1). PAE heatmaps were exported directly from PAE Viewer webserver and used directly as figure insets.

### T. thermophila strain generation

The ImTt HAP2 ectodomain hybrid::GFP *Tetrahymena* strains used in this study were made through modification of existing ΔHAP2-428 clone 5 and ΔHAP2-427 clone 6 heterokaryon strains expressing the complementary mating types (VII and VI respectively) as described earlier (Bruns and Brussard, 1974; Cole *et al*., 2014). The mutant ImTt HAP2 Ectodomain hybrid -GFP gene construct was prepared using overlap PCR of products derived from the separate amplifications of both the *Ich* ectodomain cDNA sequence and the cytosolic cDNA coding region of *T. thermophila*. The reverse and forward primers from each of these respective primer sets contained extended sequence with complementarity to the opposite product, allowing for a third PCR reaction to seal the two amplicons together. After overlap, the BclI and MluI restricted PCR product was ligated to a similarly restricted pMTT1NRK2-GFP plasmid vector (Gaertig *et al*., 1994) for purpose of attaching the GFP coding sequence to the 3’ terminus of the gene. Transformed plasmid DNA was then subsequently amplified with primers ICHHap2BamHIF and ICHHap2KpnIR in order to attach 5’ BamHI and 3’ KpnI sites for subsequent cloning.

That PCR product was then gel purified and cloned into a previously constructed “HAP2 rescue vector” which contained a pHrpl29-B cycloheximide resistance cassette as described (Cole *et al*., 2014). BamHI and KpnI restriction sites were used for insertion via T4 DNA ligase (New England BioLabs) of the restricted ImTt HAP2 Ectodomain hybrid -GFP coding sequence into this expression vector prior to transformation and amplification in *E. coli* 10G competent cells (Lucigen).

Somatic (macronuclear) transformation of *T. thermophila* was performed using this linearized plasmid DNA, with ΔHAP2-428 and ΔHAP2-427 target cells first grown to late log phase (∼1 × 10^6^ cells/mL) in NEFF medium and then starved overnight in 10 mM Tris (pH 7.5) for 24 h at ∼2 × 10^5^ cells/mL prior to transformation by biolistic bombardment (Cassidy-Hanley *et al*., 1997) using a PDS-1000/He Biolistic Particle Delivery System (Bio-Rad). Positive transformants were selected and pushed to complete macronuclear replacement by growth in NEFF medium containing 25-50 µg/mL cycloheximide. Transformants generated and used for functional tests in this study were named ImResc427 clone 5 and ImResc428 clone 1. Other *T. thermophila* strains used in experiments were the HAP2 wild-type cell lines (CU427.4 and CU428.2) and ΔHAP2-428 and ΔHAP2-427 clones generated in previous studies (Cole *et al*., 2014).

### Flow cytometry assays for cell-cell fusion

Complementary mating types of the indicated *T. thermophila* strains were grown and placed in starvation medium (10 mM Tris buffer, pH 7.5) for 24 h, then labeled with amine-reactive fluorescent dyes and subjected to mating and subsequent flow cytometry acquisition as outlined before (Pinello *et al*., 2017). Briefly, prior to labeling, 7 × 10^6^ cells were washed once in 0.1 × PBS and resuspended 1 mL of the same buffer. Then, 1mL of 0.1x PBS containing either 20 µM CFSE (Affymetrix eBioscience) or 10 µM CTFR (Life Technologies) was added, and cells were incubated in the dark for 5 m at room temperature (RT), or 15 m at 30°C for CFSE and CTFR, respectively. NEFF media was immediately added to quench unincorporated label and cells were washed and resuspended in 10 mM Tris (pH 7.5), maintained overnight, then washed again the following day and mated for 16-20 h at 30°C in petri dishes (0.5–2 × 10^6^ total cells/dish). Following mating, exconjugant cells were centrifuged (350-400 × g), fixed with IC Fixation buffer (Affymetrix eBioscience) and resuspended in 1 × PBS containing 0.3% BSA prior to acquisition on a BD FACSCantoTM II Flow Cytometer.

A minimum of 30,000 events were acquired for each mating reaction and data were analyzed using FlowJo software (FlowJo LLC). The criterion for inclusion in the functional analyses was a pairing frequency of >60% in mating cultures 3 h post mixing. Sample sizes for the crosses tested are listed in parentheses below with the total number of biological replicates over all experiments (i.e., the total number of individual matings) listed first, followed by the total number of independent experiments performed for each cross: WT α x β(10, 3); WTα x ΔHAP2β (10,3); ImResc427cl.5 β x WTα (9, 4); ImResc427cl.5 β x ΔHAP2β (3,1); ImResc428cl.1α x WT β (3,1); ImResc427cl.5 β x ImResc428cl.1α (3,1).

## Results

### A single *HAP2/GCS1* gene is present in *Ich*

To determine whether *Ich* encodes an ortholog of HAP2/GCS1, the *Ich* genome database (https://ich.ciliate.org/) was searched using the primary ectodomain sequence of *T. thermophila* HAP2 as a query *(TTHERM_01075640)*. This identified a single candidate gene (IMG5_026080) encoding a predicted single-pass transmembrane protein with strong similarity to the query sequence (alignment score=396; e-value=e⁻^111^).

To validate and refine the existing annotation available in the browser, we mapped the transcriptional start and stop sites in the gene using rapid amplification of cDNA ends (RACE) using RNA isolated from infective theronts. The 5’-RACE products identified a new ATG start codon 277 nucleotides upstream of the computationally derived translational start site, as well as an additional intron within the 5’ end of the gene (Supplementary data 2). Although mapping of the 3′ end of the transcript by RACE was unsuccessful, analysis of publicly available RNA sequence reads revealed that the junction between intron 4 and the downstream exon had been misannotated in the original gene model (Coyne *et al*., 2011; Yang *et al*., 2023). This error introduced a frameshift leading to a premature stop codon 572 nucleotides upstream of the original termination site (Supplementary data 2).

Correction of these annotation errors yielded a full-length coding sequence of 2364 nucleotides predicted to encode a 788 amino acid protein with features characteristic of HAP2/GCS1, including a predicted N-terminal signal peptide (1-28), a conserved HAP2-GCS1 domain (PF10699), a single transmembrane helix at the distal end of the ectodomain (566-588), and a positively charged cytosolic region (pI = 9.42) (589–788) containing three GPS-Palm predicted S-palmitoylation sites: C594, C595, and C598 (Ning *et al*., 2021) (Fig. 2A; Supplementary data 3; Supplementary data 4). Alignment of the deduced amino acid sequence of the mature ectodomain with the same region of HAP2/GCS1 from *T. thermophila (TTHERM_01075640),* performed using EMBOSS Needle (EMBL-EBI) (Rice *et al*., 2000), revealed homology along the entire length of the segment (46.1% identity, 64.7% similarity) (Fig. 2B). Together, these results identify IMG5_026080 as the single HAP2/GCS1 ortholog in *Ich* and establish a corrected gene model for subsequent structural and functional analyses.

### Structural features of the *Ich* HAP2/GCS1 protein

Studies have shown a strong correlation between the extracellular regions of HAP2/GCS1 orthologs and those of class II membrane fusion proteins from enveloped viruses in terms of their 3-dimensional structures (Valansi *et al*., 2017; Fédry *et al*., 2017; Pinello *et al*., 2017; Fedry *et al*., 2018). High structural similarity (TM-scores) are found in comparisons of these viral and eukaryotic class II fusion proteins which are often characterized by a three-domain architecture rich in β-strands and a hydrophobic region at the tip of domain II known as a fusion loop (Valansi *et al*., 2017). Notably, all HAP2/GCS1 fusion loops examined so far are stabilized by a salt bridge forming between a highly conserved arginine and glutamic acid (Fedry *et al*., 2018). As with the viral class II proteins, insertion of HAP2/GCS1 fusion loops into the apposed gamete membrane is accompanied by structural rearrangements including a conformational foldback and homotrimer formation to draw the transmembrane domains anchored in one gamete cell membrane and the fusion loops anchored in the partner gamete’s cell membrane close enough to allow lipid mixing and the formation of a fusion pore (Baquero *et al*., 2019; Zhang *et al*., 2021).

To determine whether the *Ich* HAP2/GCS1 protein adopts a similar protein fold to class II proteins, a structural model of its ectodomain was generated using AlphaFold3 based on the corrected amino-acid sequence described above. The resulting model was compared with the experimentally determined post-fusion structure of *Chlamydomonas reinhardtii* HAP2; PDB: 6DBS (Feng *et al*., 2018), as well as an AlphaFold3 prediction of the *T. thermophila* HAP2/GCS1 ortholog (TTHERM_01075640). The predicted *Ich* HAP2/GCS1 structure closely resembled both the *Chlamydomonas* and *Tetrahymena* HAP2/GCS1 proteins (Fig. 3A). In each case, the ectodomain forms an elongated structure in the expected post-fusion conformation composed of three β-strand–rich domains. Domain I forms a central scaffold, while domain III adopts a Fibronectin-3 (FN3)-like fold near the base of the structure as described for other HAP2/GCS1 orthologs (Feng *et al*., 2018), and domain II extends toward the distal end and contains the predicted fusion loop at its tip (Fig. 3B).

**Figure 3.**
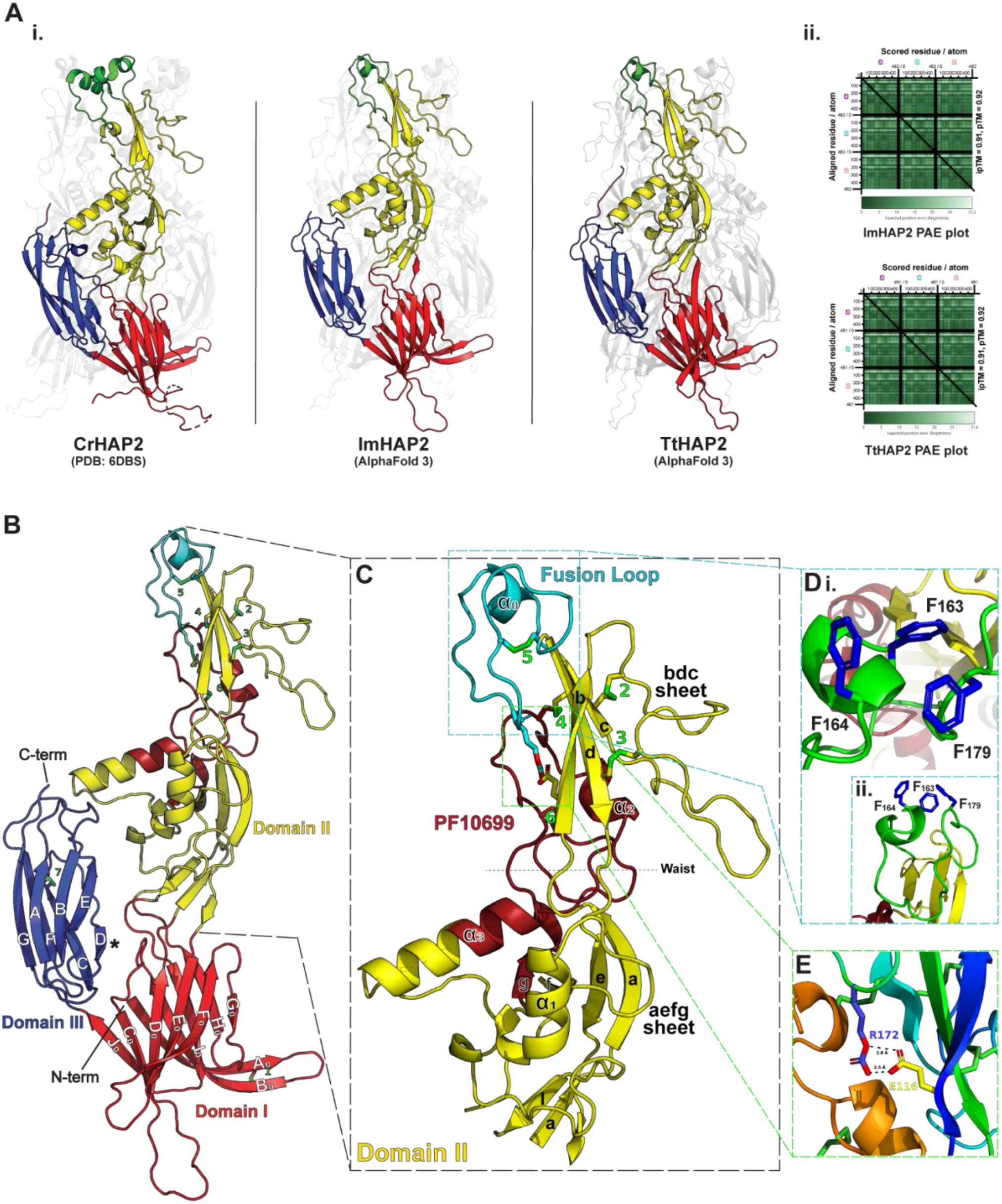
Characterization and comparative analysis of the *Ich* HAP2 ectodomain model structure. **(A, i.)** Structural comparison of the HAP2 class II fusion proteins from *Chlamydomonas reinhardtii* (PDB: 6DBS), *Ichthyophthirius multifiliis* (AlphaFold3-predicted), and *Tetrahymena thermophila* (AlphaFold3-predicted) in their post-fusion trimeric conformations. In each case, the two background protomers of the trimer are shown in light gray and the foreground protomer is colored with domain I in red, domain II in yellow, domain III in blue, and the fusion loop in cyan. **(A, ii.)** Predicted Aligned Error (PAE) plots for the two AlphaFold3-predicted HAP2 structures. In each case, labeling A, B, and C indicates the three independent chains of the trimer. Low PAE values (dark green) indicate higher confidence in inter- and intra-domain alignment, whereas lighter regions correspond to regions of higher uncertainty. Both the *Im*HAP2 and *Tt*HAP2 models showed the same high overall confidence metrics: ipTM=0.91, pTM=0.92. **(B)** Structural organization of a single *Im*HAP2 protomer from the post-fusion trimer model. **(C)** In domain II, apically exposed residues of the fusion loop (cyan) and numbered disulfide bonds (green) are indicated. The fusion loop is positioned between the c and d β-strands of the bdc β-sheet and the conserved PF10699 sequence motif (brick red) encompasses part of the HAP2-characteristic α_3_ alpha helix and the flexible waist (dotted black line) that imparts partial mobility to the fusion surface. (**D, i.)** Hydrophobic residues F163, F164, and F179 (blue) are shown as sticks projecting upward from the tip of the bipartite fusion loop in a triangular configuration consistent with a potential role in target membrane interaction (as seen in this top-down view) **(D, ii.)** a side view of the fusion surface shows the short predicted alpha helix within loop 1 from which F163 and F164 stick out. **(E)** A salt bridge conserved across HAP2 orthologs that contributes to the stabilization of the fusion loop is present in the *Im*HAP2 model between R172 and E116. These residues are shown as sticks in blue and yellow, respectively, with hydrogen bonds between the two indicated by black dashed lines.

The model showed a well-defined hydrophobic fusion loop at the apex of domain II, a region known to exhibit variability across HAP2/GCS1 orthologs (Fedry et al., 2018) (Fig. 3C). This region forms a bipartite loop located between the c and d β-strands of the ectodomain. These two separate loop segments (often referred to as loop 1 and loop 2) project outward from a single protomer in a triangular configuration where hydrophobic residues F163 and F164 are in loop 1 and F179 is part of the loop 2 (Fig. 3D), similar to the membrane-interacting architecture described for other class II fusion proteins (Fedry *et al*., 2018; Feng *et al*., 2018). A closer look at the predicted *Ich* HAP2 structural model revealed that the conserved arginine-glutamic acid pair, R172 and E116, is positioned within domain II in a manner that would permit formation of a stabilizing salt bridge, a structural feature previously shown to contribute to fusion loop stability in other HAP2/GCS1 proteins (Fédry *et al*., 2017; Pinello *et al*., 2024) (Fig. 3E). Based on this analysis, we conclude the newly annotated *Ich* gene encodes a HAP2/GCS1 protein that adopts the conserved structural framework characteristic of class II membrane fusogen.

### Stage-specific expression of HAP2/GCS1 in *Ich* theronts

In *Tetrahymena*, mating competence relies on the expression of a large number of genes involved in mating type recognition and adherence, meiosis, cell-cell fusion, karyogamy, and new macro- and micronuclear development (Miao *et al*., 2009; Xiong *et al*., 2012). At the same time, transcriptional analyses in *Ich* have shown strong stage-specific differences in gene expression between trophonts and theronts (Abernathy *et al*., 2009; Cassidy-Hanley *et al*., 2011) . Because up-regulation of *HAP2/GCS1* gene expression in *Tetrahymena* occurs when cells become mating competent (Cole *et al*., 2014), we next asked when *Ich HAP2/GCS1* gene expression occurs during the different stages of the parasite’s life cycle.

To address this question, RNA was extracted from samples of trophonts, tomites, and theronts harvested from juvenile catfish, and relative levels of *HAP2/GCS1* transcript were examined by standard and quantitative RT-PCR using β-tubulin as an internal normalization control. In the first instance, amplicons of the expected size were clearly visible in agarose gels of samples derived from theront RNAs, while only low levels of correctly sized products were generated from RNA samples from trophonts (Fig. 4A). Interestingly, trophont RNAs also generated a slightly larger PCR product (Fig. 4A) which was shown by sequencing to retain an unspliced intron (Supplementary data 1).

**Figure 4.**
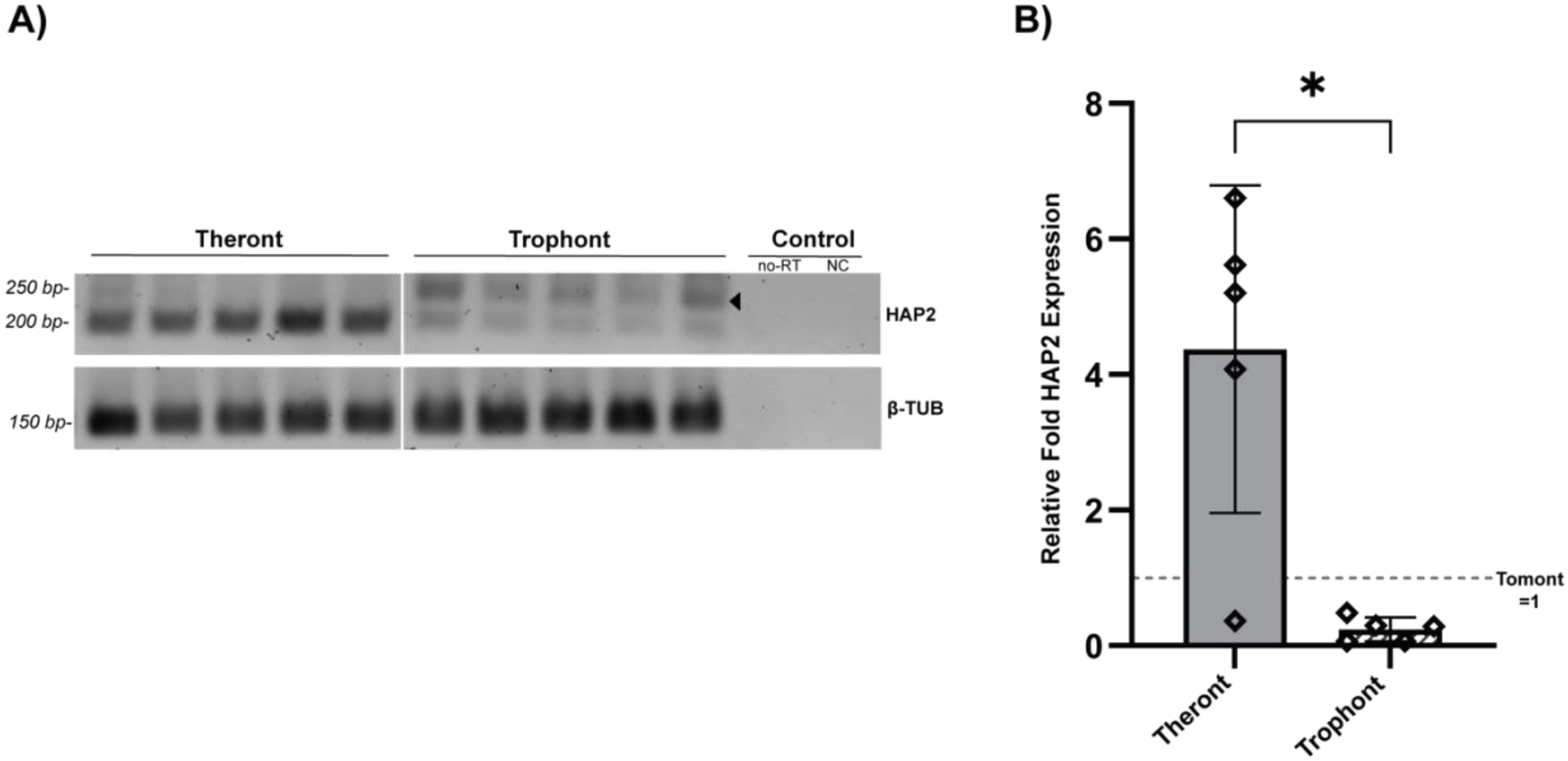
Stage-specific expression of HAP2 in *Ich*. **(A)** Agarose-gel electrophoresis of RT-PCR products from independent biological samples of different *Ich* developmental stages. RT-PCR products are shown for HAP2 (198 bp, top) and β-tubulin (153 bp, bottom). The black arrowhead marks the intron-retention HAP2 product (241 bp). **(B)** qPCR results of the relative HAP2 mRNA expression of the independent biological samples at each developmental stage (open diamonds, n=5 per stage for theront and trophont). Expression was normalized to β-tubulin, with the tomont stage set as baseline (dashed line; 1-fold). Bar height is mean, error bars ± SD. An unpaired, two-tailed Welch’s t-test found that HAP2 expression was significantly higher in the theront stage relative to the trophont stage (t = 3.81, df = 4.04, p = 0.0186).

Consistent with the results of standard PCR, quantitative expression analysis demonstrated that *Ich HAP2/GCS1* transcript levels were highest in theronts across multiple samples from theronts and trophonts (Fig. 4B). Indeed, *HAP2/GCS1* expression was ∼17 fold higher in theronts than in trophonts. Taken together, these data suggest a functional role for the *Ich HAP2/GCS1* gene product during the theront stage of the life cycle, as well as potential control of overall expression at the level of RNA splicing.

### The *Ich* HAP2 ectodomain is non-functional in *T. thermophila* conjugation

Although technical considerations preclude the use of reverse genetics in *Ich*, *Tetrahymena thermophila* can be readily transformed with foreign DNA following biolistic bombardment and homologous recombination (Cassidy-Hanley *et al*., 1997). Thus, to further test if the *Ich* HAP2/GCS1 ortholog could serve as a gamete fusogen, we asked whether its ectodomain sequence could functionally substitute for the same region of the endogenous *Tetrahymena* HAP2/GCS1 protein in matings between transgenic *T. thermophila* strains of compatible mating types.

A C’terminally-GFP-tagged interspecific gene chimera was constructed in which the *Ich HAP2/GCS1* ectodomain coding sequence was fused in-frame between the regions encoding the endogenous *Tetrahymena* signal peptide (at the 5’-end), and transmembrane and cytosolic domains (at the 3’-end) (Fig. 5A). This design preserved the native membrane anchoring and intracellular targeting machinery while specifically testing the functional compatibility of the parasite ectodomain. The tagged construct was introduced at the *HAP2/GCS1* macronuclear gene locus in previously constructed *HAP2/GCS1* knockout strains of *T. thermophila* in two different mating type backgrounds (mating types VI and VII, respectively) (Cole *et al*., 2014). The resulting transgenic lines were then starved and examined for their ability to mate and undergo fusion pore formation.

**Figure 5.**
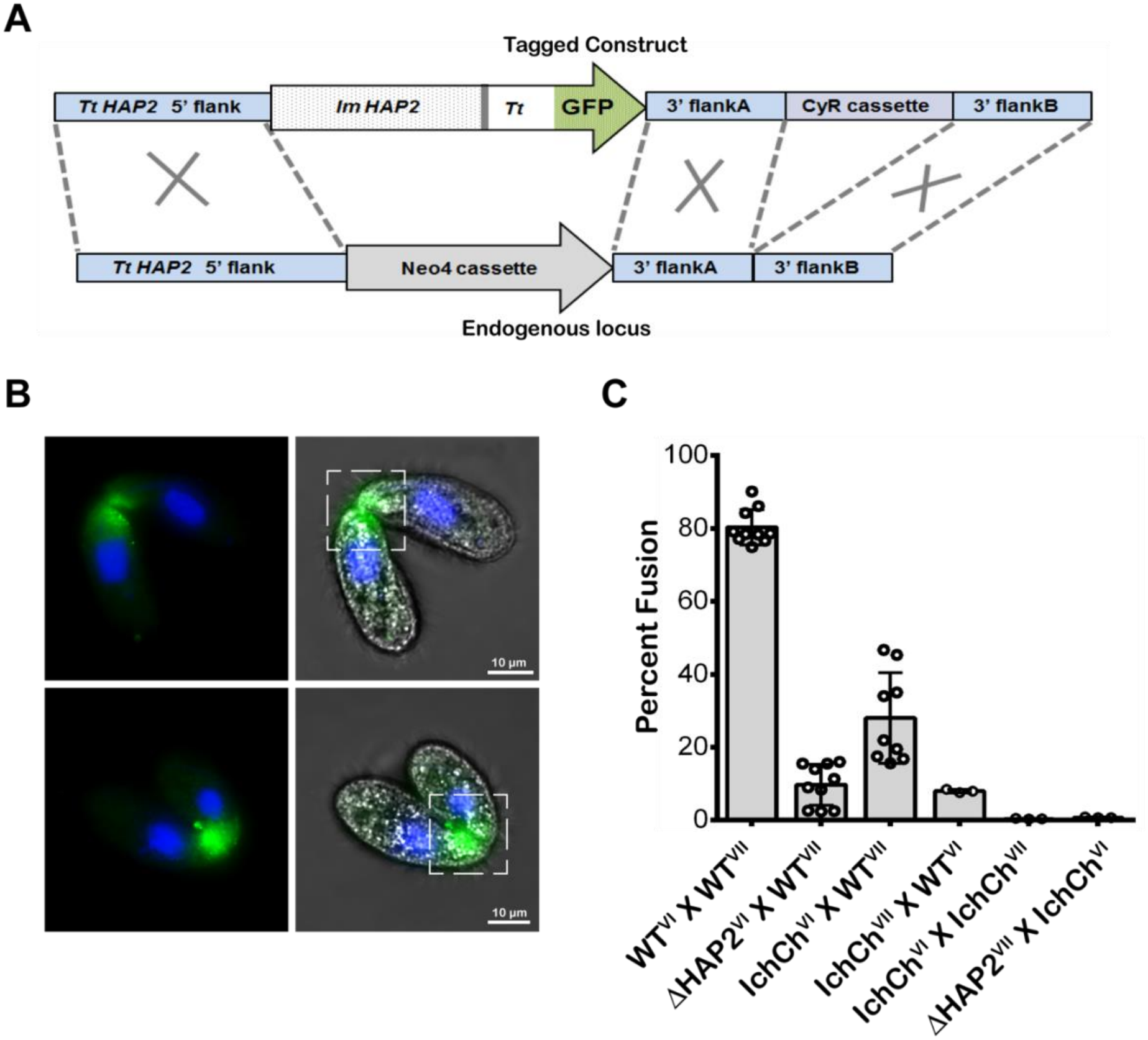
Expression and functional assays of *Im*HAP2 chimeras in *Tetrahymena* conjugation. **(A)** Schematic outlining the *ImHAP2* chimera construct design and its incorporation into the endogenous *T. thermophila ΔHAP2* locus. The resulting transgenic *T. thermophila* strains obtained harbored the ectodomain of *Im*HAP2 linked to the transmembrane and intracellular domain of *Tt*HAP2 and a C-terminal GFP-tag. The top bar depicts the tagged *ImHAP2* chimera construct sequence used in this study with its flanking 5′- and 3′-untranslated regions (light blue) which directed its homologous recombination (dashed lines with central X) into the endogenous *TtHAP2* locus. A cycloheximide resistance cassette (CyR, light purple) positioned within the 3′-untranslated region permitted selection of the transgene. The bottom bar shows the features of the endogenous *T. thermophila ΔHAP2* locus, in which the endogenous HAP2 gene had been replaced by a Neo4 cassette encoding resistance to paromomycin (light gray shaded arrow). **(B)** Two representative immunofluorescence images of the expression of the GFP-tagged *Im*HAP2 construct during mating of two compatible *T. thermophila* mating types, each carrying the tagged gene. Left are fluorescence images, right are merged fluorescence/phase contrast images where the white dashed rectangle outlines the region of pairing between the two mating types called the conjugation junction where membrane fusion pores normally open to allow exchange of gametic pronuclei and cytoplasmic contents. **(C)** Bar chart of cell-cell fusion results from flow cytometry assays of matings between different *T. thermophila* strains. Strains expressing *Im*HAP2 chimeric proteins are designated as IchCh^VI^ and IchCh^VII^, respectively (with VI and VII roman numerals indicating mating type #), and were crossed either to each other, wild type strains (WT), or strains in which the *HAP2* gene was deleted (ΔHAP2). Note the complete absence of cell-cell fusion in matings between IchCh^VI^ and IchCh^VII^ strains. Bar height is mean, error bars ± SD. Open circles represent biological replicates from individual mating experiments.

As shown previously for Δ*HAP2/GCS1* deletion strains (Cole *et al*., 2014; Pinello *et al*., 2017), complementary mating types harboring the interspecific gene chimera were able to recognize and adhere to each other (Fig. 5B). In addition, fluorescence microscopy revealed that the GFP-tagged protein chimera was expressed and localized to the conjugation junction where HAP2/GCS1-driven membrane fusion pore formation normally occurs (Fig. 5B).

Nevertheless, despite the correct localization of the interspecific protein, functional assays showed this chimera incapable of promoting fusion during *T. thermophila* sexual conjugation. Using a flow cytometry–based assay to measure cytoplasmic content mixing between mating cells (Pinello *et al*., 2017), we observed only low levels of fusion when cells expressing the chimeric gene were mixed with wild-type cells, and essentially no fusion when they were mixed with each other (Fig. 5C). In both cases, the percent fusion was roughly equivalent to that seen when *ΔHAP2/GCS1* deletion strains are mixed with wild-type or other *ΔHAP2/GCS1* knock-out partners, respectively (Fig. 5C) indicating that the ectodomain of the parasite protein is not functional in *T. thermophila* mating events.

## Discussion

In multicellular eukaryotes, sexual reproduction is generally easily recognizable through distinct biological traits; however, in unicellular eukaryotes, sex can often be difficult to detect (Dunthorn and Katz, 2010). This is particularly true of *Ich* and other parasitic protists where association with the host during a large part of the life cycle can make visualization of sexual behavior difficult. Using an alternative approach, namely gene expression profiling, we now show that mRNA transcripts encoding a conserved protein essential for gamete fusion during fertilization in a wide range of taxa are upregulated during the theront stage of *Ich* life cycle, providing new evidence for sexual reproduction in this species.

*HAP2/GCS1* expression is under developmental control in virtually all systems in which it has been studied. This includes the model ciliate, *Tetrahymena thermophila*, where mating can be synchronized and the gene becomes strongly expressed immediately following interaction between compatible mating types (Cole *et al*., 2014). In the case of *Ich*, encystment of trophonts and their subsequent division to form theronts is relatively asynchronous and there is little information about when mating-types may form or interact. Thus, the ∼17-fold higher *HAP2/GCS1* transcript levels in theronts relative to trophonts is likely an underestimate of the actual difference in stage-specific expression under ideal conditions.

In addition to variation in *HAP2/GCS1* transcript levels, analysis of RT-PCR products on agarose gels revealed stage-specific differences in transcript processing. Theronts had visibly higher levels of fully processed transcripts than did trophonts, a difference that was confirmed to be due to the presence of retained introns present within the much lower levels of trophont *HAP2/GCS1* transcripts (Fig. 4A; Supplementary data 1). Thus, control of *HAP2/GCS1* expression in *Ich* may occur at the level of both transcription and mRNA splicing. Multilevel regulation of this gamete fusion factor has already been observed in other systems, such as the colonial alga, *Gonium pectorale*, where post-translational proteolytic processing permits mating-type specific expression of HAP2/GCS1 (Kawai-Toyooka *et al*., 2014). The retained introns we found in trophont Ich *HAP2/GCS1* transcripts would result in early termination codons should translation occur and presents the intriguing possibility that in certain species stage-specific mRNA processing may represent an additional layer of cellular regulation imposed upon this important developmental factor.

As indicated above, sexual reproduction (conjugation) in free-living ciliates is preceded by the formation of mating types that are capable of self-versus-non-self-recognition resulting in the formation of mating pairs. In systems such as *Paramecium* and *Tetrahymena*, pairing frequencies can reach up to 90-95% of cells in culture when equal numbers of complementary mating types are mixed. Notably, free-swimming cell pairs are rarely, if ever seen in large-scale cultures of *Ich* theronts. Indeed, the theront stage is primarily responsible for infection, and while the low nutrient content of freshwater might be favorable for the induction of mating competence, it is still not clear whether theronts develop into true mating types.

If *Ich* does undergo sex, the absence of pairing in theront cultures could be explained in a variety of ways, perhaps the most obvious being the presence of only a single mating type in any given culture (Hurley, 1999). Laboratory-reared strains of *Ich*, including the one used here, are often derived from a single isolated trophont cell whose progeny are passaged continuously on naïve fish. While mating type determination in some ciliates is driven by stochastic processes that are capable of spawning multiple complementary mating types within a single generation (Cervantes *et al*., 2013; Orias *et al*., 2017), mating types in other species are inherited in a strictly Mendelian fashion. In the latter case, *Ich* cultures derived from single parasite might generate only one mating type and so mating pairs would only be expected to form in mixed cultures containing theronts derived from multiple different parasite strains.

A lack of cell-cell pairing could also be explained by an absence of specific environmental factors such as diurnal rhythms (Ota and Taniguchi, 2003) that are required for mating and not easily replicated in the laboratory. Alternatively, if mating takes place on the host, it might be difficult to directly visualize. As noted earlier, at least one example in which a newly invading parasite (presumably a theront) appeared to fuse with a trophont suggested that *Ich* may utilize an anisogamous mating strategy not typical of other hymenostome ciliates (Matthews *et al*., 1996). More recent unpublished results have also found cytological instances of two theronts detected within a single parasitic cavity shortly after initiation of a new infection (Guan *et al*., 2026).

Clearly, the presence of a *HAP2/GCS1* ortholog in *Ich*, by itself, cannot be construed as proof of the parasite being sexual. Not all ciliates undergo sex, and at least one asexual species of *Tetrahymena* (*T. pyriformis*) harbors what appears to be a full-length *HAP2/GCS1* homolog of unknown transcriptional expression status. To date, there is little evidence of a role for HAP2/GCS1 outside of gamete fusion and while retention of a functional *HAP2/GCS1* gene in an asexual species may be interesting, it should also be noted that mutation rates appear to be exceptionally low in ciliates (Sung *et al*., 2012; Long *et al*., 2016).

With regard to the protein itself, modeling studies indicate strong conservation in structure between the predicted *Ich* HAP/GCS1 ortholog and the overall architecture of class II fusion proteins consisting of β-strand–rich domains, and a membrane-oriented bipartite hydrophobic fusion loop (F163, F164, F179) (Fig. 3). These features, along with a predicted loop-stabilizing salt bridge (R172–E116) within domain II strongly support classification of this *Ich* gene product as a clear HAP/GCS1 ortholog. Despite this, we found that the predicted *Ich* HAP2/GCS1 ectodomain failed to support membrane fusion during sexual conjugation in *T. thermophila* (Fig. 5). This finding was not entirely surprising as similar fertility experiments in other systems testing the functional efficacy of interspecific HAP2 chimeras have shown analogous results.

For example, in the flowering plant *Arabidopsis thaliana*, male gametes engineered to contain an interspecific chimera encoding the HAP2/GCS1 ectodomain of the closely related species, *Sisymbrium irio* (89% identical) were fertile, whereas transformants expressing the same region of HAP2/GCS1 from the more diverged rice species, *Oryza sativa* (59% ectodomain identity), were not (Wong *et al*., 2010). By comparison, *Tetrahymena* and *Ich* HAP2 ectodomains only share ∼46% residue identity. Similarly, substitution of the conserved PFAM10699 domain (∼50AA) of the HAP2/GCS1 ectodomain from the malarial parasite, *Plasmodium berghei*, was not interchangeable with the same region of the algal protein in the functional studies of fertility in *Chlamydomonas reinhardtii* (Liu *et al*., 2015).

Failure of inter-species chimeras to function in these cases could be explained via structural differences between HAP2/GCS1 orthologs within critical regions of the ectodomain such as the fusion loops or potential species-specific protein-protein interaction sites. In the first case, changes in membrane phospholipid composition across taxa may alter the affinity with which different species’ fusion loops anchor in a target gamete membrane, rendering alternative versions of HAP2 fusion loops non-functional (Fedry *et al*., 2018; Feng *et al*., 2018; Baquero *et al*., 2019; Zhang *et al*., 2021). Second, studies identifying a HAP2-associated lineage-specific protein in *Chlamydomonas*, MAR1, found its function in gamete membrane adhesion regulates the fusogenic activity of HAP2/GCS1 (Pinello *et al*., 2021, 2026). These results suggest that HAP2/GCS1 may depend on ectodomain interactions with species/lineage-specific partner proteins for its proper function.

Finally, while elucidation of a sexual cycle would greatly add to our understanding of the biology of *Ich*, on a more practical level, it has the potential to facilitate the development of new tools to block disease transmission, particularly if sexual reproduction is an essential part of the life cycle. Preventive or therapeutic strategies could include the use of HAP2/GCS1-specific vaccines (Blagborough and Sinden, 2009; Hirai and Mori, 2010; Qiu *et al*., 2020; Silva *et al*., 2023; Pourhashem *et al*., 2023; Lyons, 2025), as well as small molecule drugs against this or other proteins involved in sexual development (Ojo *et al*., 2012; Keyloun *et al*., 2014).

## Supplementary material

Supplementary figures, tables and sequence data are provided in a separate file.

## Data availability

All data supporting the findings of this study are included in the article and its supplementary material. Raw data are available from the authors upon request.

## Acknowledgements

The authors thank Dr. Danielle Bruns (Department of Zoology and Physiology, University of Wyoming) and Dr. Emily Schmitt (Department of Kinesiology and Health, College of Health Sciences, University of Wyoming) for providing access to the QuantStudio™ 5 Real-Time PCR System used in this study. During the preparation of this work, sections of the manuscript were edited using ChatGPT (GPT-6.2, OpenAI, https://chatgpt.com) and authors subsequently reviewed these sections for accuracy.

## Author’s contribution

J.F.P. and T.G.C. conceived the study and supervised the project. S.S., J.F.P., S.S.B., M.H., M.U., R.A., and D.K. conducted the experimental work. S.S., S.S.B., J.F.P., D.C-H., and W-J.C. performed data analyses. J.F.P., S.S, and T.G.C. and wrote the manuscript with input from all other authors.

## Financial support

S.S. discloses support for this work from first-year graduate student support from the University of Wyoming’s Molecular and Cellular Life Sciences program, supported by the USDA National Institute of Food and Agriculture, Hatch project #9445. T.G.C. discloses support for this work from the National Institutes of Health (Office of Research Infrastructure Programs) P40 award# OD010964-18. J.F.P. discloses support for this work from start-up funds provided by the University of Wyoming and from National Institutes of Health (NIGMS) grant# R00GM146112.

## Competing interests

The authors declare no conflicts of interest.

## Ethical standards

All experiments were conducted under the guidelines of the National Institutes of Health Guide for the Care and Use of Laboratory Animals under protocol number 2011-0104 issued by the Institutional Animal Care and Use Committee (IACUC) at Cornell University, Ithaca, New York. Ethical treatment of animals was under periodic review by IACUC and the Center for Animal Resources and Education (CARE) at the College of Veterinary Medicine, Cornell University.

## Notes

### Competing Interest Statement

The authors have declared no competing interest.

