## Supplementary Materials for "Stage-specific expression of a *HAP2/GCS1* ortholog in the parasitic ciliate of freshwater fish, *Ichthyophthirius multifiliis*"

**For manuscript:**

***Corresponding author:** Jennifer F. Pinello, Email: [jpinello@uwyo.edu](mailto:jpinello@uwyo.edu)

**Supplementary Table 1:** Oligonucleotides used in this study.

| **Primer Name** | **Sequence 5' → 3'** | **Primer Use** |
| --- | --- | --- |
| ICHTtHap2EctoHybrev | GCTACCTCCTGCAATTGAAGCAATGCACGTTCC TAATGTTTTAAAACC | *ImCh* HAP2::GFP Construct |
| TtIchHap2HybtranmemFor | GGTTTTAAAACATTAGGAACTGGCATTGCTTCAATTGCAGGAGTAGC | *ImCh* HAP2::GFP Construct |
| NEWICHHap2BclIfor | GATT ACTGATCATGTTTAAATAGATAAATTTTTTTCTATTTTAATC | *ImCh* HAP2::GFP Construct |
| NEW3’GFPHap2Mlurev | TATACGACGCGTCTTTCAATTAGTAGATAGAGAGGAGATGTTG | *ImCh* HAP2::GFP Construct |
| ICHHap2BamHIF | GATTACGGATCCATGTTTAAATAGATAAATTTTTTTCTATTTTAATC | *ImCh* HAP2::GFP Construct |
| ICHHap2KpnIR | atatacGGTACCTCACCCCATGATtttgtatagtc | *ImCh* HAP2::GFP Construct |
| IchHap2Sp6RNAFor | GATTTAGGTGACACTATAGAATGTTTAAATAGATAAATTTTTCTTATTTTAATC | *in vitro* transcription |
| H2F (HAP2 forward) | CTCCTGTTGTAGCAGTATACCC | qPCR |
| H2R (HAP2 reverse) | CAGCTGCTCCACATTTACAG | qPCR |
| NTF1 (Tubulin forward) | GGTGCTGGTAACAATTGGGC | qPCR |
| NTR1 (Tubulin reverse) | AGAACCAGTACCACCTCCCA | qPCR |
| IchHAP2GSP1rev | GGAATCCATTTCTATTGTAATAATG | 5’RACE |
| IchHap2for2 | GCTAGGCTCATTGTTTACG | 5’RACE |
| IchHap2GSP3.75rev | CAGCTGCTCCACATTTACAG | 5’RACE |
| IchHap2for3 | CCGCGGAAATTTATTCTTAAC | 5’RACE |
| IchHap2GSP4rev | CCACATGTTGGTGAATCCTC | 5’RACE |
| M13Rev | CAGGAAACAGCTATGACG | Sequencing |

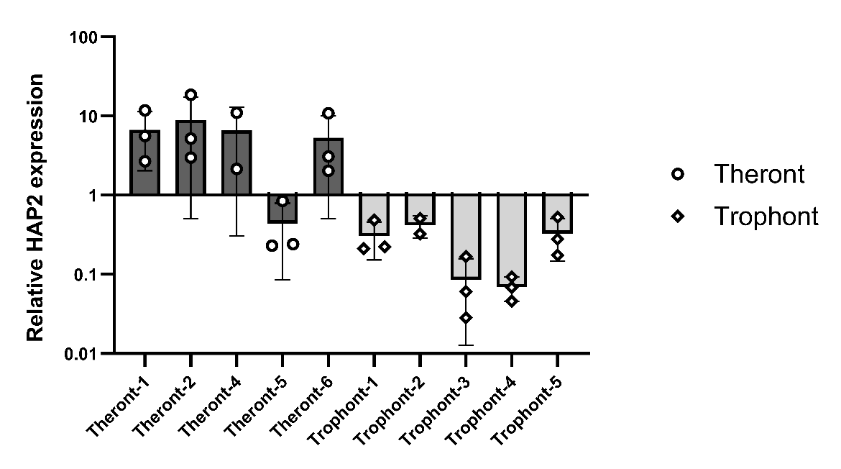

**Supplementary Figure 1.** HAP2 expression of technical triplicates (open circles) for each *I. multifiliis* biological sample collected. As with Fig. 3B, HAP2 mRNA expression quantified by qPCR and normalized to β-tubulin for each technical triplicate with its fold change set relative to the tomont stage (set as 1 for baseline). Bar height is the mean fold change expression of a single biological sample, error bars represent ± SD. Individual open circles (theronts) or open diamonds (trophonts) on each bar are the values of each technical replicate performed for that sample. The mean of these technical triplicates is shown in Fig. 3B as the relative HAP2 expression value for each biological sample.

**> Sequence of *I. multifiliis* HAP2 RT-PCR product spanning intron 2**

CTCCTGTTGTAGCAGTATACCCATTAAAGTATATGAGAGATTACGAAAGTATGCCATAAGAAAAGGTAATATCAAAAAGTGTATTTACATGCTAAGATGGATTTAATGGTAAATGATAAATAAATAAAAATATAATATAAAAAAAAAATAGAGGATTCACCAACATGTGGTTTCTAAAGAGATGAAAAAGGCGAAAAAATATTCGATTCACAAGGTTTTTGCTGTAAATGTGGAGCAGCTG

**Supplementary data 1**. The *I. multifiliis* HAP2 sequence spanning intron 2 was amplified by RT-PCR using primers H2F and H2R from an *I. multifiliis* trophont RNA sample. The larger of the two PCR products that amplified (241bp, see Fig. 4A) was extracted and cloned into the pMiniT 2.0 vector (NEB, Ipswich, MA). The resulting plasmid DNA was then sequenced (Plasmidsaurus, San Francisco, CA) using Oxford Nanopore sequencing. The same resulting *I. multifiliis* HAP2 nucleotide sequence shown here was obtained from two independent biological samples of trophonts. The gray-highlighted region is the sequence of the retained second intron.

**> Revised Annotation of *I. multifiliis HAP2* genomic DNA sequence**

ATGTTTAAATAGATAAATTTTTTTCTTATTTTAATCAAAACTTTAATCTATCTCATAATTAACTTATCTTCTCTTTTTAAATGCGAGTTTATATCCAAAACAGAAATTTAAAAATGCTACTAATCTCAGAATTTAAACGCATGTAGTGAAAAGGCAGTAATAGTACTATCATTAGAAAACAATTAAGTAATAAAAAAAAAATTATACCCAACAATATAAATATATAAAAAAGAGCACTGTTTCAGAAAAAATGACAGCCTAAATAAAATCCGTAAAAATGCCTGAAGGAAACATGTTACTTAAAAACTATATAGAAATAGAAGTGACGAAATCTCCTGTTGTAGCAGTATACCCATTAAAGTATATGAGAGATTACGAAAGTATGCCATAAGAAAAGGTAATATCAAAAAGTGTATTTACATGCTAAGATGGATTTAATGGTAAATGATAAATAAATAAAAATATAATATAAAAAAAAATAGAGGATTCACCAACATGTGGTTTCTAAAGAGATGAAAAAGGCGAAAAAATATTCGATTCACAAGGTTTTTGCTGTAAATGTGGAGCAGCTGACTTTTTTGGTTTGGGAAAAGAAGTAATGAGAGGAGTAGATTGCCTTCCATTTAATTTAAATTCAGGTAAAGAGAAATTTTTTTATCCAAAAAAAAAAAAAAAAAGAAGAAACTATTTTTTCTTTTAATCAAAAAAAAAGGTTCTGCTAGCGCTCATTGTTTACGTTTTCCAGGTAGATGGTATTCTGGCTATGAAATTTTATAATATTATATATATTATGAAATAAAAGTTGAAGTATACGAACTAGAAGGTAATAATAATAAAAAGAGGAAGCTTAAATACAAGCTAACAACAAGTACTACTGATAGAATCAAAAAATCTCCAGACAATAAGTTTCTAGTAAAAATAATCGGTGATTTTTTCCCTACATAACCTCCTCCAGTATATAATAATGTATATTTAGTACGCCCAACCCCAAACAGGCCTTAAGCTAATAATGAATTAAGAGTAAGAGTATTAGAAGGAATCTCAAATTGGATGCTAATAGAAAAGAATCAATTTACACTAGATGGAACTGAATGTAACAAAATAGGAGTCTCTTATGCTGCATTTAGGAGAGAAAATGGATCTTGTAGTAAATAAATAGGCTCTTGTTTAAAAAATCAAATAGAACATTTCTACCTTAGAGATATTGAAAGAATAAAAAAAGGGTAGCCTACTTAGAATTTACTTTTACCCAAAGGAGACTTTTAAGAAAGTTGGGATAAATAAAATAATACATAAATGATTCTTTTTATAGAAGGAAGTATGTCTACATTAATTACAATAGAAATGGATTCCGCGGAAATTTAATTCTTAACAATGTTAGGTTAAGGAAAATTTATTCTTGTAAAAATTAATAATTTTGAAAGTCATTCGGGAAGTGGAAAGTTTGAAGCTCATATTTTGAATAAATCAAGTTTCGCAGCAGAATTTAATTTGGGATTTTCTTGCGATTAAAATGTATTGCCCATTTCTGGATAAAAACTTTTTCTTAATCAAGATTAATTATTTATTTTCAAATCTAGTGTTAATGTAGTTAGTGATTTAGGAAAAACAAATAATCTTTGTAATGTTACGCTTTCTGATGCAGTTAATAATGTTTTAGATTTTGCCTAAATTACGTTCAATACAACTGATGTTGTTAGAATTAGTCCTCAAGGTAATGGAACTTATTATAATGAAAATAATAGTACTTTGAAAAAACCTTTAATAGAGGTTACTTGTAACTAAAAATGTCCTGACTTTTGGGATATTTTTTGTCATTTTAGTACTAAGTGTTTAAATAATGGTTTTAAAACATTAGGAACTGGCTTAGGAATTTTAGTAAATTTGATTTATAATATTTATTTTAAATTATAAATTTTATTTTATAGGCAACTCTTTTTATATTGATTTTTATGATAAAATCAGGTTATCTTTTTAGAATTATTCGATGTTGTTGCTCTTTTTGTTGTTCTTCATAACCTTCAGAGGAAGAAGAAGAATAATAATAAAAAAAAATGAAATAAAAATAAAAAAAATATAAATAAAAAAATGATAAACCATAAAATAGTTTATAAATATAAGAATATGAAGATAGAAAAAGATAATAAAATATAATATTTAGTTACGAGCAAGAAAAATAATATTAAAAGTAATAAAATATAATTCCCAAAAATAGAGTTAATTTGTAAAAGAAATATTCTAATATTCATAAGTAAAATTCAAGTGTTAATTAAAATATTTATAATCAAAACGAAAATTAAATAATTCCAATTTAAAAATAAAAAGTTTATGCAAATATAAATTCTAAATCTCCATATTTTAAAATATTTCATTTCTAAAATAATTTTAGTTTCAAGCTATTTAGAAAATTCATTGAAAACGAAACTTTATATGAACTTCCTAAAAACTCTTAAATCTTAAAATTAGTAAAATATTATTAAATGTATAAACATATTAATATTTTAATTAAAAATTAGATTAATCAAAAATTTAATAATGAAGATTAGTTAAAGAGTAAATTTCTTTATGTAATTTAATAAAATGAAGATGATATTATTTAATATTATCCTTTGTATCACTTAATTTAATGA

**Supplementary data 2.** The annotated genomic DNA sequence of *I. multifiliis* *HAP2/GCS1*, showing the corrected gene structure and revised intron–exon boundaries. The newly identified start and stop codons are highlighted red. The original computationally−derived incorrect start and stop codons are highlighted green. The newly confirmed introns are highlighted gray. The IchHAP2GSP1rev primer used for 5’ RACE is highlighted magenta. The original mis-annotation of intron four (which had incorrectly extended it thirty-seven nucleotides) is highlighted cyan.

**> New Full-length *I. multifiliis* HAP2 cDNA sequence**

ATGTTTAAATAGATAAATTTTTTTCTTATTTTAATCAAAACTTTAATCTATCTCATAATTAACTTATCTTCTCTTTTTAAATGCGAGTTTATATCCAAAACAGAAATTTAAAAATGCTACTAATCTCAGAATTTAAACGCATGTAGTGAAAAGGCAGTAATAGTACTATCATTAGAAAACAATTAAAGCACTGTTTCAGAAAAAATGACAGCCTAAATAAAATCCGTAAAAATGCCTGAAGGAAACATGTTACTTAAAAACTATATAGAAATAGAAGTGACGAAATCTCCTGTTGTAGCAGTATACCCATTAAAGTATATGAGAGATTACGAAAGTATGCCATAAGAAAAGGTAATATCAAAAAGTGTATTTACATGCTAAGATGGATTTAATGAGGATTCACCAACATGTGGTTTCTAAAGAGATGAAAAAGGCGAAAAAATATTCGATTCACAAGGTTTTTGCTGTAAATGTGGAGCAGCTGACTTTTTTGGTTTGGGAAAAGAAGTAATGAGAGGAGTAGATTGCCTTCCATTTAATTTAAATTCAGGTTCTGCTAGCGCTCATTGTTTACGTTTTCCAGGTAGATGGTATTCTGGCTATGAAATTTTATAATATTATATATATTATGAAATAAAAGTTGAAGTATACGAACTAGAAGGTAATAATAATAAAAAGAGGAAGCTTAAATACAAGCTAACAACAAGTACTACTGATAGAATCAAAAAATCTCCAGACAATAAGTTTCTAGTAAAAATAATCGGTGATTTTTTCCCTACATAACCTCCTCCAGTATATAATAATGTATATTTAGTACGCCCAACCCCAAACAGGCCTTAAGCTAATAATGAATTAAGAGTAAGAGTATTAGAAGGAATCTCAAATTGGATGCTAATAGAAAAGAATCAATTTACACTAGATGGAACTGAATGTAACAAAATAGGAGTCTCTTATGCTGCATTTAGGAGAGAAAATGGATCTTGTAGTAAATAAATAGGCTCTTGTTTAAAAAATCAAATAGAACATTTCTACCTTAGAGATATTGAAAGAATAAAAAAAGGGTAGCCTACTTAGAATTTACTTTTACCCAAAGGAGACTTTTAAGAAAGTTGGGATAAATAAAATAATACATAAATGATTCTTTTTATAGAAGGAAGTATGTCTACATTAATTACAATAGAAATGGATTCCGCGGAAATTTAATTCTTAACAATGTTAGGTTAAGGAAAATTTATTCTTGTAAAAATTAATAATTTTGAAAGTCATTCGGGAAGTGGAAAGTTTGAAGCTCATATTTTGAATAAATCAAGTTTCGCAGCAGAATTTAATTTGGGATTTTCTTGCGATTAAAATGTATTGCCCATTTCTGGATAAAAACTTTTTCTTAATCAAGATTAATTATTTATTTTCAAATCTAGTGTTAATGTAGTTAGTGATTTAGGAAAAACAAATAATCTTTGTAATGTTACGCTTTCTGATGCAGTTAATAATGTTTTAGATTTTGCCTAAATTACGTTCAATACAACTGATGTTGTTAGAATTAGTCCTCAAGGTAATGGAACTTATTATAATGAAAATAATAGTACTTTGAAAAAACCTTTAATAGAGGTTACTTGTAACTAAAAATGTCCTGACTTTTGGGATATTTTTTGTCATTTTAGTACTAAGTGTTTAAATAATGGTTTTAAAACATTAGGAACTGGCTTAGGAATTTTAGCAACTCTTTTTATATTGATTTTTATGATAAAATCAGGTTATCTTTTTAGAATTATTCGATGTTGTTGCTCTTTTTGTTGTTCTTCATAACCTTCAGAGGAAGAAGAAGAATAATAATAAAAAAAAATGAAATAAAAATAAAAAAAATATAAATAAAAAAATGATAAACCATAAAATAGTTTATAAATATAAGAATATGAAGATAGAAAAAGATAATAAAATATAATATTTAGTTACGAGCAAGAAAAATAATATTAAAAGTAATAAAATATAATTCCCAAAAATAGAGTTAATTTGTAAAAGAAATATTCTAATATTCATAAGTAAAATTCAAGTGTTAATTAAAATATTTATAATCAAAACGAAAATTAAATAATTCCAATTTAAAAATAAAAAGTTTATGCAAATATAAATTCTAAATCTCCATATTTTAAAATATTTCATTTCTAAAATAATTTTAGTTTCAAGCTATTTAGAAAATTCATTGAAAACGAAACTTTATATGAACTTCCTAAAAACTCTTAAATCTTAAAATTAATTAATCAAAAATTTAATAATGAAGATTAGTTAAAGAGTAAATTTCTTTATGTAATTTAATAAAATGAAGATGATATTATTTAATATTATCCTTTGTATCACTTAATTTAATGA

**Supplementary data 3.** The corrected 2,364-nucleotide *I. multifiliis* HAP2 coding sequence including stop codon.

**>Newly annotated ImHAP2 amino acid sequence**

MFKQINFFLILIKTLIYLIINLSSLFKCEFISKTEIQKCYQSQNLNACSEKAVIVLSLENNQSTVSEKMTAQIKSVKMPEGNMLLKNYIEIEVTKSPVVAVYPLKYMRDYESMPQEKVISKSVFTCQDGFNEDSPTCGFQRDEKGEKIFDSQGFCCKCGAADFFGLGKEVMRGVDCLPFNLNSGSASAHCLRFPGRWYSGYEILQYYIYYEIKVEVYELEGNNNKKRKLKYKLTTSTTDRIKKSPDNKFLVKIIGDFFPTQPPPVYNNVYLVRPTPNRPQANNELRVRVLEGISNWMLIEKNQFTLDGTECNKIGVSYAAFRRENGSCSKQIGSCLKNQIEHFYLRDIERIKKGQPTQNLLLPKGDFQESWDKQNNTQMILFIEGSMSTLITIEMDSAEIQFLTMLGQGKFILVKINNFESHSGSGKFEAHILNKSSFAAEFNLGFSCDQNVLPISGQKLFLNQDQLFIFKSSVNVVSDLGKTNNLCNVTLSDAVNNVLDFAQITFNTTDVVRISPQGNGTYYNENNSTLKKPLIEVTCNQKCPDFWDIFCHFSTKCLNNGFKTLGTGLGIL**A**TLFILIFMIKSGYLFRIIRCCCSFCCSSQPSEEEEEQQQKKMKQKQKKYKQKNDKPQNSLQIQEYEDRKRQQNIIFSYEQEKQYQKQQNIIPKNRVNLQKKYSNIHKQNSSVNQNIYNQNENQIIPIQKQKVYANINSKSPYFKIFHFQNNFSFKLFRKFIENETLYELPKNSQILKLINQKFNNEDQLKSKFLYVIQQNEDDIIQYYPLYHLIQ

**Supplementary data 4.** The corrected deduced amino acid sequence of *I. multifiliis* HAP2 protein. The predicted primary sequence is shown with important features highlighted in color. The N-terminal signal peptide is highlighted yellow, the conserved HAP2/GCS1 domain (PFAM10699) green, the predicted fusion loop gray, the conserved R172 and E116 salt bridge residues red with white text, the transmembrane helix blue, and the predicted palmitoylation sites magenta. The correction of the intron 4 mis-annotation (Supplementary data 2) resulted in a revised predicted protein sequence following bolded residue A573 within the transmembrane helix.
